# The Pim3 kinase is required for spontaneous axon regeneration after spinal cord injury in lampreys and zebrafish

**DOI:** 10.64898/2026.12.01.770480

**Authors:** Ana Salgueiro-Lago, Laura González-Llera, Gabriel N. Santos-Durán, Álvaro J. Arana, Cecilia Jiménez-López, Juan Pérez-Fernández, Laura Sánchez, Antón Barreiro-Iglesias

## Abstract

Unlike mammals, lampreys and zebrafish retain the ability to spontaneously regenerate injured spinal axons. Identifying the molecular mechanisms underlying this regenerative capacity could reveal new therapeutic targets for spinal cord injury (SCI). Our previous transcriptomic analyses identified *pim3*, encoding a serine/threonine kinase involved in cell survival in non-neuronal cells, as a gene upregulated following pro-regenerative baclofen treatment in injured lampreys. Here, we investigated the role of Pim3 in spontaneous axonal regeneration after complete SCI in larval sea lampreys and zebrafish. We found that *pim3* is expressed in central nervous system neurons in both species and that its expression increases rapidly after SCI in zebrafish. Pharmacological inhibition of Pim3 with M-110 significantly reduced axonal regeneration in lampreys and axonal bridging across the lesion site in zebrafish. Moreover, CRISPR/Cas9-mediated somatic disruption of *pim3* in zebrafish reproduced the regenerative deficit, providing independent genetic evidence for its involvement in axonal regeneration. Impaired regeneration was accompanied by alterations in locomotor performance in both species. Interestingly, Pim3 inhibition did not significantly affect caspase activation in injured lamprey descending neurons, suggesting that its pro-regenerative function may involve mechanisms beyond the suppression of apoptotic signalling. Together, our findings identify Pim3 as a previously unrecognised regulator of spontaneous axonal regeneration in evolutionarily distant vertebrates and highlight this kinase as a potential molecular target for investigating strategies to promote spinal cord repair in non-regenerating vertebrates.

## 1. Introduction

Spinal cord injury (SCI) disrupts the neural pathways that connect the brain with spinal circuits, frequently resulting in permanent motor and sensory deficits. In mammals, spontaneous regeneration of injured central nervous system (CNS) axons is extremely limited due to the combined effects of an inhibitory extracellular environment and a reduced intrinsic capacity of mature neurons to activate regenerative growth programs (Zheng and Tuszynski, 2023). In contrast, several non-mammalian vertebrates, including lampreys and zebrafish, retain a remarkable capacity to regenerate injured spinal axons and recover motor function after SCI (Wood and Cohen, 1979; Jacobs et al., 1997; Cornide-Petronio et al., 2011; Wehner et al., 2017; Herman et al., 2018; Cigliola et al., 2020; Fies et al., 2021; Tsata and Wehner, 2021; González-Llera et al., 2022, 2024a, 2024b; González-Llera and Barreiro-Iglesias, 2026). These regeneration-competent vertebrates provide valuable experimental models for identifying molecular mechanisms that promote axonal regrowth and may reveal evolutionarily conserved regulators of CNS repair.

Lampreys are particularly well suited for investigating the cellular and molecular mechanisms underlying axonal regeneration following SCI. After a complete spinal cord transection, larval lampreys spontaneously regenerate descending axons, establish new synaptic connections and progressively recover locomotor function (Wood and Cohen, 1979; Jacobs et al., 1997; Oliphint et al., 2010; Cornide-Petronio et al., 2011; Katz et al., 2020; Fies et al., 2021; González-Llera et al., 2022, 2024b). However, axon regeneration is not equally successful in all injured descending neurons. The lamprey brainstem contains 36 large, individually identifiable reticulospinal neurons whose regenerative capacities are heterogeneous and highly reproducible, even when their axons run in similar spinal cord regions that offer a permissive environment for axonal regrowth (Jacobs et al., 1997). Interestingly, differences in regenerative ability are associated with differences in neuronal survival. Reticulospinal neurons with a low probability of axonal regeneration frequently undergo delayed retrograde degeneration and apoptotic cell death following SCI (Shifman et al., 2008). This process involves the activation of caspase-dependent signalling pathways, including components of the extrinsic apoptotic pathway (Barreiro-Iglesias and Shifman, 2012, 2015; Hu et al., 2013; Barreiro-Iglesias et al., 2017; Sobrido-Cameán and Barreiro-Iglesias, 2018). Thus, neuronal survival and axonal regeneration are closely associated in the lamprey model of SCI, although the molecular mechanisms regulating these processes may not necessarily be identical. These characteristics make lampreys a useful model for investigating whether candidate molecular regulators influence axonal regeneration, neuronal survival, or both.

Zebrafish also provide a vertebrate model of great interest for studying the mechanisms of spontaneous spinal cord regeneration. Larval zebrafish exhibit rapid axonal regrowth across the lesion site and recovery of locomotor function within days following SCI (Ohnmacht et al., 2016; Wehner et al., 2017; Cigliola et al., 2020; Keatinge et al., 2021). Their small size, optical accessibility and rapid regenerative response facilitate the analysis of axonal regeneration and behavioural recovery, while allowing pharmacological and genetic manipulations to be performed efficiently. Importantly, CRISPR/Cas9-mediated somatic mutagenesis in zebrafish larvae has emerged as a powerful approach for identifying genes required for successful axonal regeneration after SCI (Keatinge et al., 2021). The combination of lamprey and larval zebrafish models therefore provides an opportunity to investigate the functional relevance of candidate regeneration-associated molecules in two evolutionarily distant vertebrate species.

Using the lamprey model, our group has previously shown that activity of γ-aminobutyric acid type B (GABAB) receptors expressed in descending neurons promotes neuronal survival and axon regeneration after a complete SCI (Romaus-Sanjurjo et al., 2018, 2019). Moreover, treatments with the GABAB agonist baclofen promoted axon regeneration in identifiable descending neurons of lampreys (Romaus-Sanjurjo et al., 2018). Importantly, subsequent work revealed that baclofen treatment promotes neurological recovery in a preclinical murine model of compression SCI (de Sousa et al., 2022, 2023, 2025) and that early baclofen administration correlates with improved neurological recovery in human SCI patients (Cragg et al., 2019).

Transcriptomic profiling of baclofen-treated lamprey brainstems after SCI identified *pim3*, which encodes a member of the proviral integration site for Moloney murine leukaemia virus (PIM) family of serine/threonine kinases, among the most significantly upregulated genes (ranked 18th), pointing to this kinase as a potential mediator of axon regeneration (Sobrido-Cameán et al., 2020).

The PIM family comprises three evolutionarily conserved serine/threonine kinases, PIM1, PIM2 and PIM3 (Narlik-Grassow et al., 2014). Unlike many other protein kinases, PIM kinases are constitutively active, and their biological functions are primarily regulated through changes in gene expression and protein stability (Narlik-Grassow et al., 2014). Most studies investigating PIM kinases have focused on their roles in cancer, where they participate in the regulation of cell proliferation, metabolism, survival and migration (Narlik-Grassow et al., 2014; Santio and Koskinen, 2017). Specifically, PIM kinases are well-established regulators of cell survival in non-neuronal cells through their ability to modulate apoptotic signalling pathways (Li et al., 2026). Moreover, PIM3 has been implicated in the regulation of intracellular signalling pathways, including signal transducer and activator of transcription 3 (STAT3) signalling (Chang et al., 2010), which could be relevant to the cellular responses required for tissue repair. Despite these findings, the potential involvement of PIM3 in CNS axonal regeneration has remained unexplored.

Given previous transcriptomic data (Sobrido-Cameán et al., 2020) and the established functions of PIM kinases in cell survival and other related cellular processes, PIM3 emerges as a candidate regulator of the neuronal response to SCI. However, whether PIM3 activity is necessary for spontaneous axonal regeneration, and whether its potential pro-regenerative function depends on the inhibition of neuronal apoptosis, remain unknown. Here, we investigated the role of PIM3 in spinal cord regeneration using larval sea lampreys and larval zebrafish. We first examined *pim3* expression in the injured CNS and subsequently assessed the effects of pharmacological PIM3 inhibition on axonal regeneration and locomotor recovery. In zebrafish, we complemented pharmacological inhibition with CRISPR/Cas9-mediated somatic disruption of *pim3* to further investigate its functional requirement during axon regeneration. Finally, we examined caspase activation in identified lamprey descending neurons to explore the relationship between PIM3 activity, axonal regeneration and apoptotic signalling. Our findings identify the PIM3 kinase as a previously unrecognised regulator required for successful axonal regeneration following SCI in two regeneration-competent vertebrate species and support a regenerative function that cannot be explained by its previously described anti-apoptotic effects.

## 2. Methods

### 2.1. Animals

Experiments were performed following European Union (Directive 2010/63/EU) and Spanish guidelines (RD 53/2013) on animal experimentation. All animal experiments were approved by the Committee of Bioethics at the University of Santiago de Compostela (Galicia, Spain; lamprey experiments licence number: 15012/2020/011; zebrafish experiments licence number: 01/20/LU-003).

Mature larval sea lampreys, *Petromyzon marinus* L. (more than 100 mm in body length, 5 to 7 years of age), were collected from the river Ulla (Galicia, Spain) with permission from the Xunta de Galicia (licence number: AUPES 10/2021) and kept in freshwater aquaria (at 14 °C and fed with baker’s yeast) in the fish facilities of the Faculty of Biology of the University of Santiago de Compostela (code of the facility: ES150780263301) until they were used for the experimental procedures. Lamprey larvae were randomly assigned to the different experimental groups. Animals were deeply anaesthetised with 0.1% tricaine methanesulfonate (MS-222) in lamprey Ringer solution (137 mM NaCl, 2.9 mM KCl, 2.1 mM CaCl2, 2 mM HEPES; pH 7.4) before experiments.

Wild-type zebrafish, *Danio rerio*, were kept and raised under standard conditions (Westerfield, 2000) in the zebrafish facilities of the Faculty of Veterinary Science of the University of Santiago de Compostela (code of the facility: ES270280346401). For experimental analyses, we used zebrafish embryos and larvae between 0 and 5 days post-fertilization (dpf). Embryos were collected from the breeding tanks and were divided into Petri dishes with 30 mL of reverse-osmosis-purified water at a density of approximately 100 embryos per dish until they were used for the experiments. Zebrafish were randomly assigned to the different experimental groups and were deeply anaesthetised with 0.02% MS-222 (Sigma) in E3 medium (for a 60× solution in ddH_2_O: NaCl 0.3 M, KCl 10.2 mM, CaCl_2_ · 2 H_2_O 19.8 mM, MgSO_4_ · 7 H_2_O 19.8 mM) before experiments.

The specific number of animals used for each experiment is indicated below or in the figures.

### 2.2. Complete spinal cord injury in larval lampreys

Complete transection SCI in larval sea lampreys was performed as previously described (Barreiro-Iglesias et al., 2014). Briefly, the spinal cord was exposed at the level of the 5^th^ gill opening by making a longitudinal incision of the body wall with a #11 scalpel. A complete spinal cord transection was performed with spring scissors (15024-10, Fine Science Tools). Completeness of the SCI was confirmed under the microscope by visualising the spinal cord cut ends after surgery and was confirmed 24 h later by checking that there were no caudally propagating movements below the site of injury after head stimulation with a pair of forceps. After surgery, larvae were allowed to recover in individual tanks (in 150 mL of freshwater) at 19.5 °C for 1, 2 or 10 weeks.

### 2.3. pim3 in situ hybridisation on lamprey brain sections

Total RNA was obtained from the brains of 3 larval sea lampreys by using the TriPure reagent (Roche). Complementary DNA (cDNA) synthesis from total RNA was catalysed with Superscript III reverse transcriptase (Invitrogen) using random hexamer primers (Invitrogen). For polymerase chain reaction (PCR) amplification, specific primers (forward: 5′-GTGGATTTGGCACCGTCTAC-3′, reverse: 5′-CATGATGAGCACGAAGCTGT-3′) were designed based on the *P. marinus pim3* transcript sequence (GenBank accession number XM_032954456.2) using Primer3Plus (Untergasser et al., 2012). The amplified fragment was cloned into pGEM-T Easy vectors (Promega) and sequenced by the sequencing service of the University of Santiago de Compostela (Santiago de Compostela, Spain). This confirmed that we cloned the corresponding 233-bp cDNA fragment of the sea lamprey *pim3* transcript.

Templates for riboprobe generation were obtained by PCR amplification of the cloned *pim3* cDNA fragment using the primers mentioned above, although in this case the reverse primer also included the sequence of the T7 promoter (TAAGCTTTAATACGACTCACTATAGGGAGA). For the generation of sense riboprobes, the sequence of the T7 promoter was included in the forward primer. Digoxigenin (DIG)-labelled riboprobes were synthesised using the amplified fragments as templates and T7 RNA polymerase (MB080; Nzytech).

Colourimetric in situ hybridisation was performed as previously described (Sobrido-Cameán et al., 2021a, 2021b). Briefly, the brains of control unlesioned (n = 5) and 1 week post-lesion (wpl) (n = 5) animals were fixed by immersion overnight in 4% paraformaldehyde (PFA) in phosphate-buffered saline (PBS) at 4 °C. They were cryoprotected with 30% sucrose in PBS, embedded in Neg-50 (Epredia), frozen in liquid nitrogen-cooled isopentane, and cut serially on a cryostat (14 µm thickness) in transverse planes. Sections were mounted on SuperFrost Plus^®^ glass slides (Epredia). The sections were incubated with DIG-labelled antisense riboprobes (1 µg/mL) at 70 °C overnight in hybridisation mix and treated with RNase A (Sigma) in the post-hybridisation washes. Then, the sections were incubated with a sheep anti-DIG antibody conjugated to alkaline phosphatase (1:2000; Cat. # 11093274910, Roche) overnight at 4 °C. The colourimetric reaction was conducted using BM Purple (Roche) at 37 °C until the signal was clearly visible. The sections were mounted using Mowiol^®^ (Sigma). No staining was observed in the sections incubated with the sense probes (not shown).

### 2.4. Pim3 pharmacological inhibition in lampreys

Lampreys with a complete SCI were treated with the selective PIM3 inhibitor M-110 (SML0962, Sigma, CAS #: 1395048-49-3; IC_50_ for PIM3 of 47 nM and of 2.5 µM for PIM1 and PIM2). Larval lampreys were treated 3 times per week (at 10 µM) for 2 (FLICA labelling, see below) or 4 weeks (tracer labelling, see below), starting 1 h after the SCI surgery by adding 150 µL of the M-110 stock solution (10 mM in dimethyl sulfoxide [DMSO]) to the 150 mL of water where the animals were left after surgery (the 150 mL of water were also replaced on each day of the pharmacological treatments). Control animals with a complete SCI were treated with 150 µL of DMSO on the same days. Larvae were allowed to recover until 2 or 10 wpl, when they were processed for caspase detection with fluorochrome-labelled inhibitors of caspases (FLICA) or tracer labelling experiments (see below), respectively.

### 2.5. FLICA assay in lampreys for the detection of activated caspases

The Image-iT LIVE Green Poly Caspases Detection Kit (Cat. No. I35104, Invitrogen) was used to detect activated caspases (caspase-1, -3, -4, -5, -6, -7, -8 and -9) in identifiable descending neurons (the M1, M2, M3, M4, I1, I2, I3, I4, B1, B2, B3, B4, B5, B6, Mth and mth’ neurons) in the brains of control or M-110-treated sea lamprey larvae at 2 wpl. This kit contains 1 vial (component A of the kit) of the FLICA reagent (FAM-VAD-FMK). The reagent associates a fluoromethyl ketone (FMK) moiety with a caspase-specific amino acid sequence [valine-alanine-aspartic acid (VAD)]. A carboxyfluorescein group (FAM) is attached as a fluorescent reporter. The FLICA reagent interacts with the enzyme active site of an activated caspase via the recognition sequence and then attaches covalently through the FMK moiety. Experiments for the detection of activated caspases in whole-mounted brain preparations using FLICA labelling were done as previously described (Barreiro-Iglesias and Shifman, 2012; Sobrido-Cameán et al., 2018).

### 2.6. Analysis of swimming dynamics in lampreys

The assessment of swimming ability of larval lampreys was made from 1-minute and 5-minute video recordings (iPhone 13 Pro Max camera at 60 frames per second, Apple). At 10 wpl, control and M-110-treated larvae were placed in an aquarium (36 × 23 × 10.5 cm) and, after 30 min of acclimatisation, swimming activity was initiated by pinching the tail of the larva using forceps.

To extract swimming dynamics from the video recordings, we tracked the animals using DeepLabCut 2.3 (Mathis et al., 2018), a Python software package that performs motion capture based on transfer learning with deep neural networks. The obtained data were analysed using custom-written MATLAB R2020b scripts. For video analysis, first, three labels were placed in 40 frames chosen randomly from each video: one in the mouth, another in the gill region, and the last one in the tip of the tail. Using the DeepLabCut skeleton function, two segments were created using these labels, one connecting the mouth’s and gills’ labels to extract the position of the head, and another connecting the gills’ and tail’s labels to extract the position of the body. The network was then trained, and once the training was evaluated, videos were analysed to extract the trajectories of the labels and the angles of the skeleton segments. In cases in which insufficient labelling performance was observed, a refinement process was performed by selecting outlier frames and refining the labels for additional rounds of training. To determine the amplitude of swimming movements, the body angle was first calculated relative to the head angle. Then, the body position was plotted over time and the MATLAB function *findpeaks* was used to extract the maximum amplitudes in both directions (right and left with respect to the body midline). Amplitudes were determined by calculating the angle for each swimming cycle with respect to the midline. The analysis was done by isolating events from the original 5 min videos in which the animals were swimming straight, until reaching a total of 30 s analysed per animal, so that turning events that would impact on the obtained amplitudes were avoided. The total duration of swimming behaviour analysed was determined by the number of swimming events that could be extracted in animals with low swimming performance. Swimming frequency was calculated by dividing the number of swimming cycles by time. To calculate the swimming speed, the position of the head in the X and Y axes was extracted during a continuous swimming event of 1 min, and the distance travelled between adjacent frames was calculated using the arc length formula. The instantaneous velocity was calculated by dividing the distance travelled between adjacent frames by time. Total distance in the 1-minute swimming event was calculated by summing the individual arc distances, and velocity was determined by dividing the travelled distance by time. The length of the swimming chamber was compared to its video image in pixels to provide a reliable conversion index so that the distance travelled could be translated into centimetres.

### 2.7. Tracer labelling of regenerated identifiable neurons in larval lampreys

Axon regeneration was assessed in 10 wpl control and M-110-treated larval lampreys using Neurobiotin (Vector) as a retrograde tracer as previously described (Sobrido-Cameán et al., 2019). Briefly, at 10 wpl (and after the swimming analyses) a second complete spinal cord transection was performed 5 mm below the site of the original transection, and the tracer was applied to the rostral end of the transected spinal cord with the aid of a minute pin (#000). Animals were allowed to recover for 1 week to allow transport of the neuronal tracer from the application point to the soma of descending neurons. Since the original SCI is a complete spinal cord transection, only neurons whose axons regenerate at least 5 mm below the site of injury are labelled by the tracer. The presence of Neurobiotin in whole-mounted brains was detected using Avidin D conjugated to fluorescein isothiocyanate (FITC) (dilution 1:500; Vector) after 4% PFA fixation.

### 2.8. Generation of zebrafish pim3 crispants

#### 2.8.1. CRISPR guide design for pim3, sgRNA template generation, in vitro transcription, and purification

To generate F0 crispants (somatic mutants) for *pim3*, single-guide RNAs (sgRNAs) were designed to target exons 1 and 2 of the zebrafish *pim3* locus using CRISPRscan, following the design criteria described by Moreno-Mateos et al. (2015). The reference genome used was danRer11. Initially, the design strategy prioritised exon 1 to induce frameshift mutations as close as possible to the ATG start codon, thereby maximising early truncation and functional disruption. Because candidate exon 1 guides showed lower predicted performance, additional guides targeting exon 2 were included to increase overall editing efficiency and to favour larger deletions across the locus. The three selected *pim3*-targeting sgRNAs, together with a non-targeting control sgRNA targeting green fluorescent protein (GFP), are summarised in Table 1. The GFP sgRNA does not recognise any zebrafish genomic site (we used wild-type zebrafish, which do not express GFP) and served as a negative control. The sequence of this guide was obtained from the study by Tsarouchas et al. (2018), in which it was also used as a control in CRISPR experiments in zebrafish with SCI.

**Table 1.**
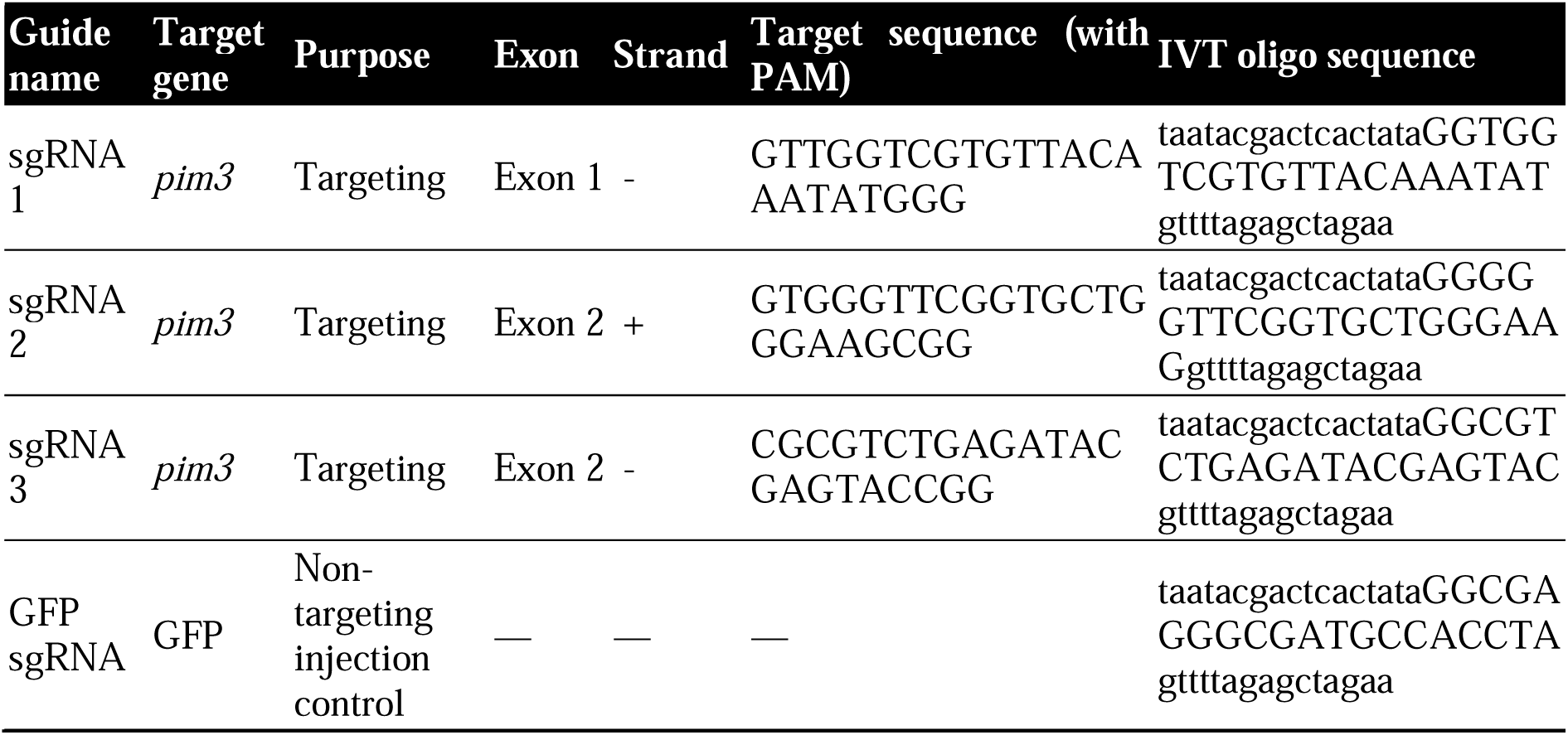
sgRNAs used for *pim3* CRISPR mutagenesis and injection controls. sgRNA, single-guide RNA; PAM, protospacer-adjacent motif; IVT, in vitro transcription.

sgRNAs were generated by *in vitro* transcription (IVT) from PCR-amplified templates using a guide-specific primer carrying the protospacer and a universal primer. Template amplification was performed using iProof™ High-Fidelity DNA Polymerase (Bio-Rad). IVT was carried out using a T7 MAXIscript-based transcription system (Invitrogen). sgRNAs were purified by LiCl/EDTA precipitation, followed by 100% ethanol precipitation at −80 °C, washing with 70% ethanol, centrifugation, and resuspension in diethyl pyrocarbonate-treated water.

#### 2.8.2. RNP assembly, injection mix, and embryo microinjection

Genome editing was performed using recombinant TrueCut™ Cas9 Protein v2 (Invitrogen). Cas9 and pooled sgRNAs were assembled into ribonucleoprotein (RNP) complexes at a 1:1 molar ratio (total sgRNA:Cas9), pre-incubated for 10 min, and kept on ice until injection. The CRISPR injection mix was prepared in nuclease-free water and contained 800 ng/µL Cas9, 160 ng/µL total sgRNA (three *pim3*-targeting sgRNAs at equal contribution; ~53.3 ng/µL each), 0.2 M KCl, and 0.05% tracking dye.

Embryos were microinjected at the one-cell stage using a Narishige IM-31 microinjector. Injections were delivered into the yolk beneath the blastomere, aiming for the yolk-cell interface, with an injected volume of 1-2 nL per embryo. For downstream molecular analyses, individual embryos were genotyped.

#### 2.8.3. DNA extraction and PCR genotyping

At 72 h post-fertilization (hpf), genomic DNA was extracted using a Chelex-100 protocol. Embryos were boiled in 100 µL of 10% Chelex-100 (Bio-Rad) at 100 °C for 15 min, followed by Proteinase K treatment (Roche CustomBiotech) at 56 °C for 1 h, and final enzyme inactivation at 100 °C for 15 min. *pim3* target regions from DNA extracts were amplified for genotyping and Sanger-based insertion/deletion (indel) analysis using exon-specific amplicons (primer sequences and amplicon details are shown in Table 2). PCR was performed using AmpliTaq Gold DNA Polymerase (Applied Biosystems) in an MJ3 thermal cycler. PCR products were verified on 1% agarose gels (iNtRON Biotechnology) prepared in 0.5× Tris-acetate-EDTA and stained with SYBR® Safe DNA Gel Stain (Invitrogen). DNA fragments were visualised using a UVA transilluminator.

**Table 2.**
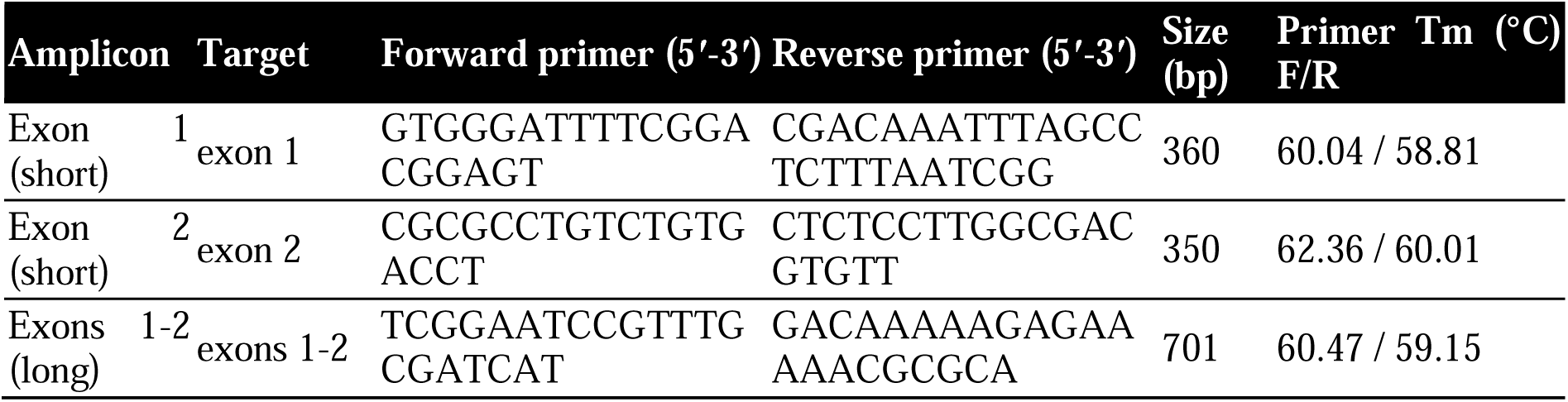
Primers used for *pim3* genotyping and Sanger-based indel analysis. bp, base pairs; Tm, melting temperature; F/R, forward/reverse.

#### 2.8.4. Sanger sequencing, TIDE deconvolution, and downstream data processing

PCR products were cleaned using ExoSAP and subjected to Sanger sequencing using the BigDye Terminator v3.1 Cycle Sequencing Kit on an ABI 3730xl DNA Analyzer. Both forward and reverse primers were used for sequencing. The resulting chromatograms (.ab1 files) were inspected for suitability for indel deconvolution, and low-quality traces were excluded prior to analysis. Chromatograms were inspected and aligned in Benchling and analysed using TIDE (Tracking of Indels by DEComposition; Brinkman et al., 2014; web implementation; accessed 5 Nov 2025). TIDE was run with default parameters using an indel size range of ±10 bp. Goodness-of-fit (R²) was used as a quality-control (QC) metric. Decompositions with clearly poor fits were excluded, typically when R² was < 0.8. A small number of lower-R² fits were retained when chromatogram quality around the cut site was still adequate and the inferred indel spectrum was supported by concordant results across repeated readouts from the same embryo. Editing at both exon 1 and exon 2 was assessed, whenever possible, using complementary long and short amplicons. The long amplicon spanned the exon 1-exon 2 interval and could recover alleles carrying deletions that removed primer-binding sites required for the short amplicons. However, Sanger read length and trace quality limited the assessment of target sites more distant from the sequencing primer. The long amplicon was therefore analysed as separate TIDE readouts for the target sites that could be evaluated, whereas short amplicons provided complementary local readouts for each exon. For exon 2, two guide-specific readouts were analysed. Each TIDE run was processed independently and run-specific alignment and decomposition parameters were recorded in the corresponding tide_report_settings outputs. Multiple guide- and/or amplicon-specific TIDE runs derived from the same embryo were treated as repeated molecular readouts of a single biological sample rather than as independent observations.

For each sample, the frameshift fraction was defined as the sum of all non-wild-type indel classes whose indel size was not divisible by three, as reported by the TIDE decomposition. For repeated TIDE runs within the same guide and embryo, frameshift and total indel estimates were summarised using two complementary approaches: (i) a conservative summary based on the maximum value observed across runs, and (ii) a union summary computed as the complement of the product of the per-run non-edited fractions. This union metric was used as a descriptive composite summary under an independence approximation and was not interpreted as a formal probability estimate. Guide-level summaries were then aggregated at the exon level, with exon 1 represented by a single guide and exon 2 represented by the combination of its two guide-specific readouts. To obtain a proxy of functional knockout (KO) across exons 1 and 2, exon-level frameshift estimates were combined using the same complement-of-non-edited-fraction framework. Thus, a conservative KO proxy was calculated from the conservative exon 1 and exon 2 estimates, whereas a union KO proxy was calculated from the corresponding union summaries. By construction, the union KO proxy is greater than or equal to the conservative estimate. Because the different exon- and amplicon-level readouts derive from the same biological sample, these combined metrics were interpreted as descriptive summaries rather than as formal independent-probability estimates.

TIDE decomposition summary files (tide_report_decomp_sum-*.csv) were processed in R v4.3.2 using a custom script that recursively parsed the exon- and guide-specific folder structure, computed per-run frameshift, in-frame, total indel and wild-type fractions, and generated embryo-level guide, exon and global KO summaries. Analyses were descriptive, and no inferential statistical tests were applied. The analysis pipeline used packages including readr, dplyr, tidyr, stringr, purrr, tibble, ggplot2, scales, forcats and patchwork.

### 2.9. Gross morphological analysis of control vs pim3 crispant larvae

Control (injected with Cas9 and the GFP sgRNA) and *pim3* crispant (injected with Cas9 and the 3 sgRNAs against *pim3*) 4 dpf larvae were euthanised by MS-222 (Sigma) overdose and fixed by immersion in 4% PFA for 1 h. Samples were then rinsed in PBS and mounted with 70% glycerol in PBS.

### 2.10. Complete spinal cord injury in zebrafish

Complete spinal cord transections in 3 dpf zebrafish larvae were performed as previously described (Ohnmacht et al., 2016; González-Llera et al., 2024a). Briefly, 3 dpf zebrafish were anaesthetised in E3 medium containing 0.02% MS-222 (Sigma). Larvae were transferred to a Petri dish with a roughened surface. Following removal of excess water, the larvae were placed in a lateral position, and the tip of a sharp 30 G × 1/2″ hypodermic needle was used to transect the dorsal part of the trunk at the level of the urogenital pore. Care was taken to avoid injuring the notochord. After the complete transection SCI, larvae were returned to E3 medium. Injured animals were checked 1 h after surgery to confirm that they were correctly injured (i.e. they had a full transection SCI but did not have bulging tissue coming from an injured notochord). Injured larvae were allowed to recover for 6 hours or 2 days in 24-well plates (in groups of 5 larvae per well with 2 mL of E3 medium) after the SCI. Control injured (DMSO-treated or crispant controls) animals were always processed in parallel to treated (M-110-treated or *pim3* crispants) injured animals. For hybridisation chain reaction (HCR) in situ hybridisation experiments, control age-matched uninjured animals were processed in parallel to injured animals.

### 2.11. HCR in situ hybridisation in zebrafish

HCR RNA fluorescence in situ hybridisation (RNA-FISH) was performed on 16-µm-thick transverse cryostat sections to detect *pim3* transcripts and assess their localisation in neurons by using *elavl3* expression as a neuronal marker. Zebrafish samples were fixed with 4% PFA in PBS for 1 h at 4 °C, cryoprotected in 30% sucrose in PBS and embedded in Tissue Tek. Sections were mounted on SuperFrost Plus® glass slides (Epredia). Sections were processed according to an adapted HCR Gold RNA-FISH protocol (Molecular Instruments). Following post-fixation, ethanol permeabilization, and prehybridisation for 30 min at 37 °C, sections were incubated overnight at 37 °C with probe sets targeting the zebrafish *pim3* and *elavl3* transcripts. After washing to remove unbound probes, HCR amplification was performed using the corresponding fluorescent hairpin amplifiers, labelled with the HCR Gold Amplifiers X1-466 (for *elavl3*) and X2-546 (for *pim3*) fluorophores, at room temperature overnight in the dark. Sections were subsequently washed, counterstained with 4′,6-diamidino-2-phenylindole (DAPI), and mounted in Mowiol® (Sigma).

### 2.12. Pim3 pharmacological inhibition in zebrafish

M-110 (Sigma, see above) was diluted in DMSO at a stock concentration of 10 mM. For treatments in larval zebrafish, 2 µL of the stock solution was diluted in 2 mL of E3 (working dilution of 10 µM). Injured wild-type larvae were treated right after injury in groups of 5 animals per well in 24-well plates for 2 days until they were 5 dpf [2 days post-lesion (dpl)]. Control injured animals were treated with 2 µL of DMSO.

### 2.13. Analysis of swimming behaviour in zebrafish after a complete SCI

For swimming analyses, 5 dpf (2 dpl) larvae were transferred to 24-well plates (1 animal per well). Before measuring locomotor activity, larvae were acclimatised for 3 min in darkness inside the ZebraBox. Locomotor activity was assessed in a ZebraBox (Viewpoint Life Sciences) using a dark-light test consisting of three cycles of alternating light and dark phases (6 min per phase; 36 min in total). Tracking data were obtained using ZebraLab (Viewpoint Life Sciences), which provided the parameter of total swimming distance. The scale factors provided by the system were x scale = 0.00993485, y scale = 0.00993485, and scale unit = millimetres. Distances were converted from millimetres to centimetres.

### 2.14. Whole-mount anti-acetylated alpha-tubulin immunofluorescence in zebrafish larvae

At 2 dpl, zebrafish larvae were euthanised by MS-222 (Sigma) overdose and then fixed with 4% PFA in PBS for 1 h at 4 °C. After washing in PBS with 0.1% Tween (PBST), larvae were processed for tissue permeabilization as previously described (John et al., 2022). Then, larvae were incubated with a mouse monoclonal anti-acetylated alpha-tubulin antibody (1:300; T6793, Sigma; RRID: AB_477585) for 3 nights at 4 °C. Then, they were rinsed in PBST and incubated for 2 nights at 4 °C with an FITC-conjugated goat anti-mouse antibody (1:200; F2761, Invitrogen; RRID: AB_2536524). Antibodies were diluted in PBS with 1% Triton X-100 and 4% bovine serum albumin. Larvae were mounted with 70% glycerol in PBS. Control and treated larvae were always processed in parallel, and the same antibody solutions were used for both control and treated animals in each experiment. Controls omitting the primary antibody led to no staining at all.

### 2.15. Imaging and quantifications

Photographs of lamprey brain sections processed for in situ hybridisation and of whole-mounted 4 dpf zebrafish processed for gross morphological analyses were taken with an Olympus microscope (BX51, Olympus) equipped with a digital camera (Olympus DP70).

Body length and eye diameter of 4 dpf larval zebrafish were measured with the Fiji software (Schindelin et al., 2012).

A Stellaris 8 confocal microscope (Leica) was used to acquire images of whole-mounted lamprey brains labelled with Neurobiotin or FLICA, zebrafish sections processed for HCR in situ hybridisation and whole-mounted larval zebrafish labelled with acetylated alpha-tubulin immunofluorescence.

The quantification of Neurobiotin-labelled (regenerated) giant identifiable neurons in lamprey brain whole-mounts was performed on the confocal images or under the Leica fluorescence microscope. Then, we calculated the percentage of regenerated identifiable neurons per animal.

For the quantification of fluorescence intensity of FLICA samples, images were always acquired under the same confocal microscope conditions for control and treated animals. Quantification of mean fluorescence intensity (mean grey value) of each identifiable neuron was done using the Fiji software (Schindelin et al., 2012). For each identifiable neuron, the mean of three background readings was subtracted from the measured fluorescence intensity. A mean value of fluorescence intensity in arbitrary units (a.u.) was then obtained for each animal based on the value obtained for each identifiable descending neuron.

The number of *pim3*-positive HCR in situ hybridisation profiles was quantified by using the Fiji software (Schindelin et al., 2012) in spinal cord sections rostral to the site of injury and in corresponding sections of uninjured zebrafish larvae. Images were always acquired under the same confocal microscope conditions for control animals and animals at 6 h post-lesion (hpl). Five sections were analysed per animal (one out of every four consecutive sections) and a mean value of the number of profiles per section was then obtained for each animal. The spinal cord was delineated as the region of interest (ROI) based on DAPI staining in the blue channel, and the ROI was applied to the red fluorescence channel corresponding to *pim3* expression. The red channel was thresholded to identify positive signals, converted into a binary image, and analysed using the *Analyze Particles* function to quantify the number of positive profiles. The same threshold settings were applied to all images to ensure consistent detection criteria across samples.

As an indicator for axon regeneration in zebrafish larvae, we determined the extent of continuous labelling of axons across the SCI site in whole-mount preparations, termed axonal bridging. We determined the dorsoventral thickness of the bridge at its narrowest point in the confocal photomicrographs by using the LAS X Office software (Leica).

Figures were prepared using Adobe Photoshop 2024 (Adobe Inc.). Minor adjustments to brightness and contrast were performed only after quantitative analyses. For HCR in situ hybridization images, the pim3 signal was pseudocoloured magenta for visualization purposes.

### 2.16. Statistical analyses

Each experiment with locomotor analyses or cell/fluorescence quantifications was carried out in a minimum of 3 different clutches of animals (biological replicates) for each different drug treatment, and a minimum of 10 animals were included in each experimental group. Each dot in the graphs represents one animal, and n numbers for each experimental group are indicated above or in the figures. Statistical analyses were performed with Prism 9 (GraphPad software, La Jolla, CA, USA). Normality of the data was determined with the D’Agostino-Pearson test. To determine statistically significant differences (p < 0.05) between two groups of normally distributed data, we used an unpaired (Student’s) t-test. To determine statistically significant differences between two groups of non-normally distributed data, we used a Mann-Whitney U test. Data are provided as mean ± S.E.M. Exact p-values are given in the figures.

## 3. Results

### 3.1. Pim3 expression in individually identifiable lamprey descending neurons

In previous work, we showed that baclofen treatment promotes axonal regeneration of identifiable descending neurons following complete SCI in lampreys (Romaus-Sanjurjo et al., 2018). In a subsequent study, we performed an RNA sequencing (RNA-seq) analysis of the brainstem, which contains the descending neurons, of larval sea lampreys treated with baclofen after complete SCI (Sobrido-Cameán et al., 2020). This transcriptomic analysis identified 82 differentially expressed genes at 9 dpl, including 64 upregulated and 18 downregulated genes, in baclofen-treated animals compared to vehicle-treated controls (Sobrido-Cameán et al., 2020). Among the most significantly upregulated transcripts after baclofen treatment was *pim3*, which ranked 18^th^ among significantly upregulated genes (log fold change (logFC) = 0.63, false discovery rate (FDR)-adjusted p value = 6.8 × 10 ^6^; Sobrido-Cameán et al., 2020).

For the RNA-seq analysis, total RNA was extracted from the entire brainstem (Sobrido-Cameán et al., 2020), a heterogeneous brain region comprising descending and non-descending neurons as well as glial cells. To determine whether *pim3* is expressed specifically in identifiable descending neurons, we performed in situ hybridisation labelling. We focused on the M1, M2, M3 and I1 descending neurons, which can be reliably identified in transverse brain sections. *pim3* in situ hybridisation revealed strong expression in the somata of M1, M2, M3 and I1 neurons in both uninjured control animals and animals at 1 wpl (Fig. 1a,b).

**Figure 1.**
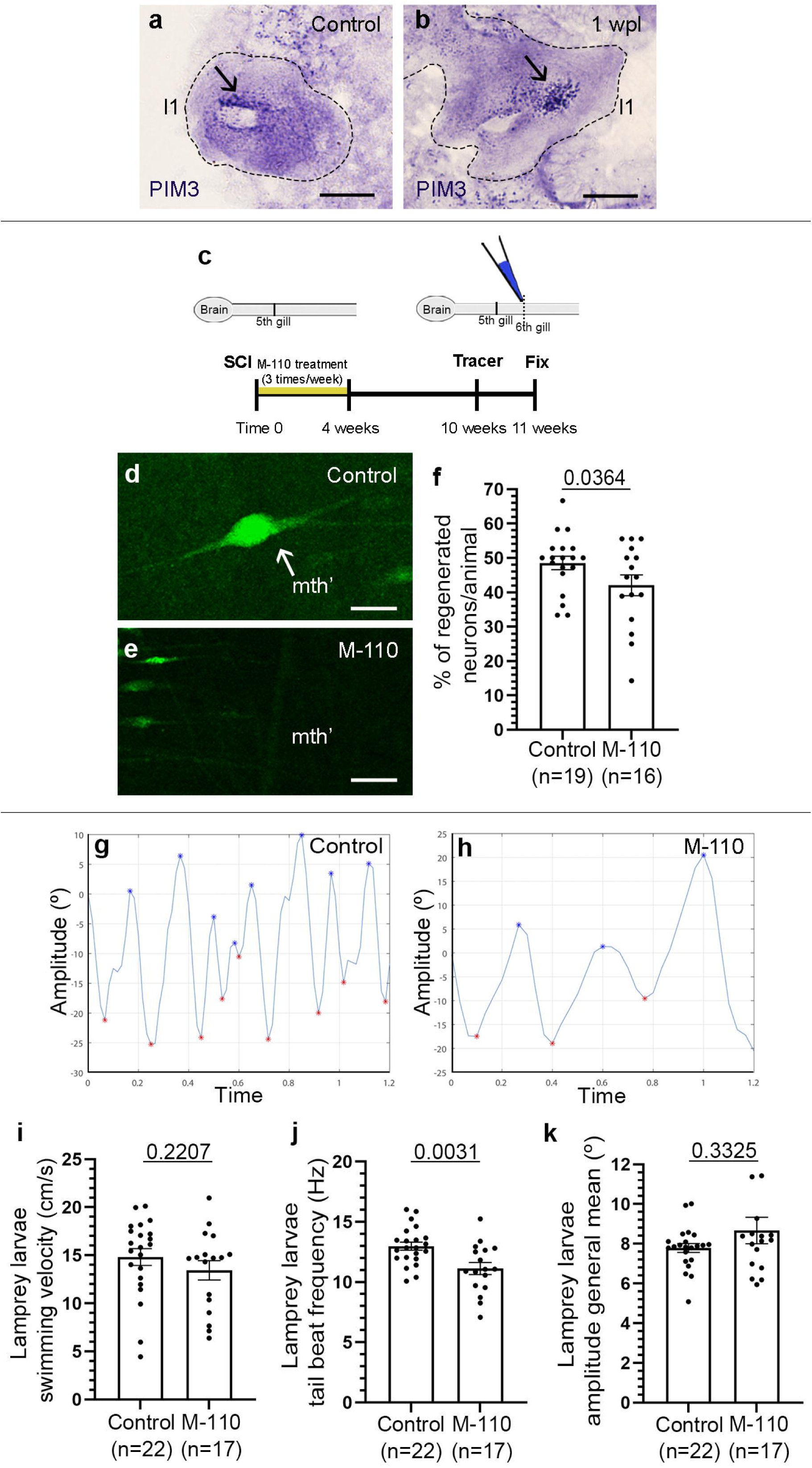
*pim3* is expressed in identifiable descending neurons and its pharmacological inhibition reduces axonal regeneration and alters swimming performance after SCI in larval sea lampreys. (a, b) Representative photomicrographs of transverse brain sections showing *pim3* expression in the identifiable I1 descending neuron of uninjured control (a) and 1 wpl (b) larval sea lampreys, as revealed by in situ hybridisation. Dashed lines delineate the neuronal somata, and arrows indicate *pim3* expression. (c) Schematic representation of the experimental design used to assess axonal regeneration following complete SCI. Larval lampreys were treated with the selective Pim3 inhibitor M-110 (10 µM) or vehicle (DMSO) three times per week during the first 4 weeks after SCI. At 10 wpl, a second spinal cord transection was performed 5 mm caudal to the original lesion site, followed by Neurobiotin tracer application. Animals were fixed 1 week later to assess retrograde labelling of regenerated descending neurons. (d, e) Representative confocal photomicrographs showing a retrogradely labelled mth’ neuron in a control (d) animal but not in a M-110-treated (e) animal. (f) Quantification of the percentage of regenerated identifiable descending neurons per animal in control (n = 19; 48.51 ± 1.96%) and M-110-treated (n = 16; 42.02 ± 3.04%) groups (Unpaired t test; p = 0.0364). (g, h) Representative traces of swimming movement amplitude over time in control (g) and M-110-treated (h) larvae at 10 wpl. (i-k) Quantification of swimming velocity (i; Mann-Whitney test; p = 0.2207), tail-beat frequency (j; Unpaired t test; p = 0.0031), and mean swimming amplitude (k; Mann-Whitney test; p = 0.3325) in control (n = 22) and M-110-treated (n = 17) animals at 10 wpl. M-110 treatment significantly reduced the percentage of regenerated descending neurons and tail-beat frequency, whereas swimming velocity and mean swimming amplitude were not significantly affected. Data are presented as mean ± SEM, with each dot representing one animal. Scale bars: a, b, d, e: 50 µm

Taken together, these results show that baclofen treatment, which promotes axon regeneration (Romaus-Sanjurjo et al., 2018), increases *pim3* expression in the injured lamprey brainstem and that *pim3* is expressed in identifiable descending neurons.

### 3.2. Pim3 inhibition reduces axon regeneration and affects swimming recovery after SCI in lampreys

Based on the expression data, we treated larval sea lampreys with the highly selective PIM3 inhibitor M-110 during the first 4 weeks following complete SCI. No external signs of toxicity were observed in treated animals (e.g., oedema, bleeding or depigmentation). At 10 wpl, M-110 treatment significantly reduced axonal regeneration in individually identifiable descending neurons compared with DMSO-treated controls (Fig. 1c-f). Pharmacological inhibition of Pim3 did not significantly affect swimming velocity (Fig. 1i), but significantly reduced tail-beat frequency (Fig. 1j). Swimming movement amplitude was higher in M-110-treated animals, although this difference was not statistically significant (Fig. 1g,h,k). This increase in amplitude could help compensate for the reduced tail-beat frequency and maintain comparable swimming velocity. Together, these findings suggest that Pim3 activity contributes to spontaneous axonal regeneration in individually identifiable descending neurons and that the reduction in axon regeneration is associated with changes in swimming kinematics after SCI in lampreys.

### 3.3. Pim3 expression increases after a complete SCI in zebrafish

To test whether Pim3 plays an evolutionarily conserved role in promoting spontaneous axonal regeneration in regenerating vertebrates, we moved to the larval zebrafish model.

First, we took advantage of publicly available single-cell RNA-seq data (Farnsworth et al., 2020) of embryonic/larval zebrafish up to 5 dpf (which overlaps with the age of the larval zebrafish SCI model: 3 to 5 dpf). The single-cell RNA-seq data revealed widespread expression of *pim3* in the CNS of uninjured animals (Fig. 2a). Then, to confirm *pim3* expression in neurons of the uninjured and injured CNS, we performed HCR in situ hybridisation. This confirmed strong and widespread expression of the *pim3* transcript in neurons (*elavl3*-positive) of the rhombencephalon and spinal cord of both control uninjured 78 hpf animals and 6 hpl animals (Fig. 2b-f). Moreover, quantification of *pim3*-positive HCR in situ hybridisation profiles revealed a significant increase in *pim3* expression in the spinal cord rostral to the site of injury as compared to uninjured age-matched controls (Fig. 2c-g). These findings reveal expression of *pim3* in neurons of the zebrafish CNS and that a complete SCI induces a rapid increase (6 hpl) in *pim3* expression.

**Figure 2.**
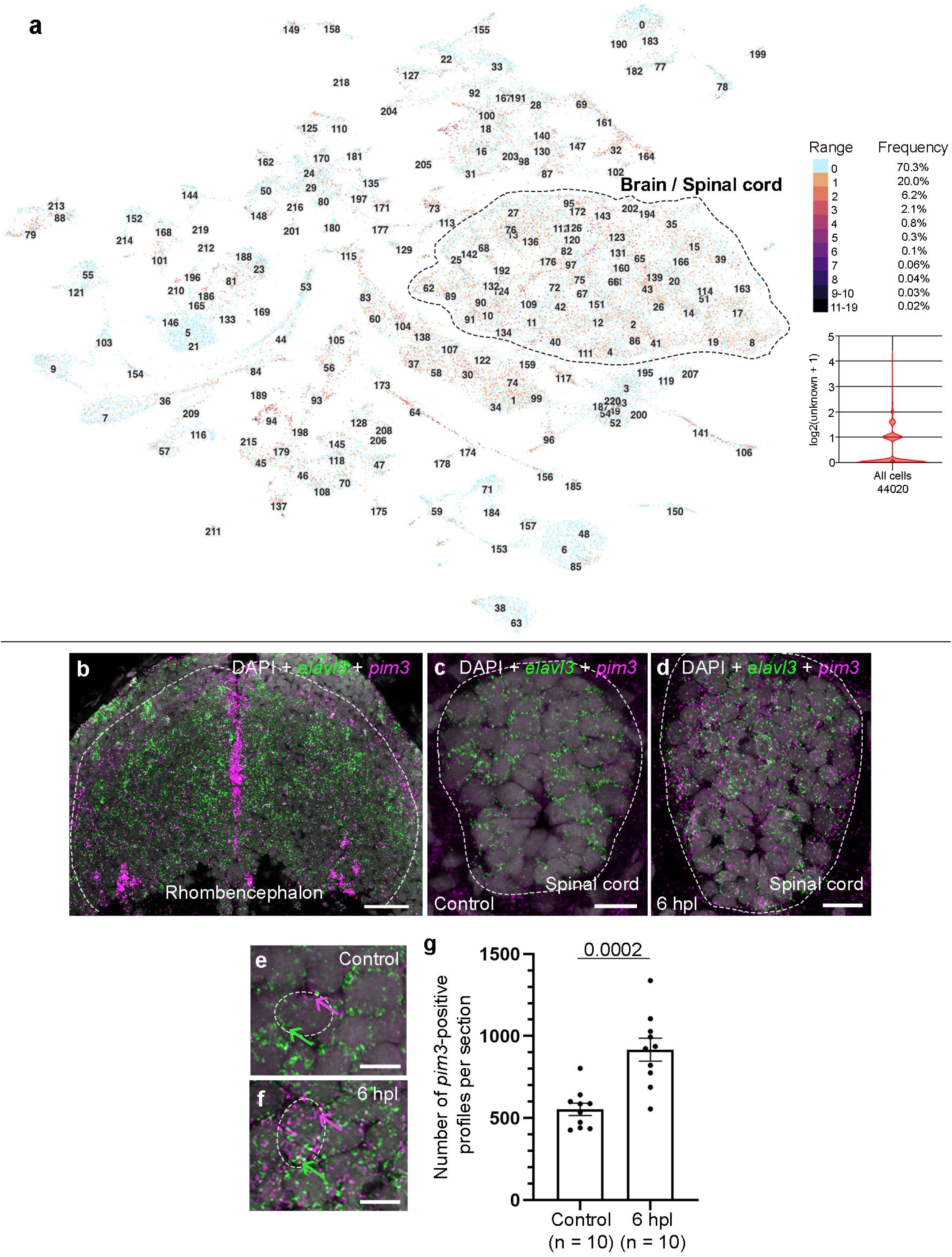
*pim3* is expressed in neurons of the zebrafish CNS, and its expression increases rapidly after a SCI 3 dpf. (a) scRNA-seq (Farnsworth et al., 2020) visualization showing the distribution of *pim3* expression across cell populations, including those corresponding to the brain and spinal cord (dashed outline). Cells are coloured according to *pim3* expression levels, and numbers indicate the different cell clusters. The colour scale represents expression levels, while the violin plot shows the distribution of *pim3* expression across all analysed cells. (b) Representative confocal photomicrograph of a transverse section of a 6 hpl zebrafish rhombencephalon showing *pim3* (magenta) and the neuronal marker *elavl3* (green) expression, as revealed by HCR in situ hybridisation. (c, d) Representative confocal photomicrographs of transverse spinal cord sections from uninjured control larvae (c) and larvae at 6 hpl (d), showing *pim3* (magenta) and *elavl3* (green) expression. (e, f) Higher-magnification views of spinal cord sections from control (e) and 6 hpl (f) larvae, illustrating *pim3* expression in *elavl3*-positive neurons (dashed circles and arrows). DAPI counterstaining is shown in grey. Dashed lines in (b-d) delineate the CNS and individual neurons in (e-f). (g) Quantification of the number of *pim3*-positive profiles per spinal cord section in control (n = 10; 553.2 ± 37.16 positive profiles) and 6 hpl (n = 10; 916.7 ± 70.21 positive profiles) larvae. A significant increase in *pim3* expression was observed at 6 hpl compared with uninjured controls. Data are presented as mean ± SEM, with each dot representing one animal. The exact p-value is indicated in the graph (Unpaired t test; p = 0.0002). Scale bars: b: 30 µm; c,d: 10 µm; e, f: 5 µm.

### 3.4. Pim3 inhibition reduces axon regeneration after SCI in zebrafish

Based on the expression data, we treated larval zebrafish with the PIM3 inhibitor M-110 following complete SCI. No external signs of toxicity were observed in treated animals (e.g., oedema, bleeding or depigmentation). At 2 dpl, M-110-treated 5 dpf larvae showed a significant reduction in the regeneration of the axonal bridge as compared to DMSO controls (Fig. 3a-d). Thus, the pharmacological data, as in lampreys, indicate that Pim3 activity is required for spontaneous axon regeneration after a complete SCI.

**Figure 3.**
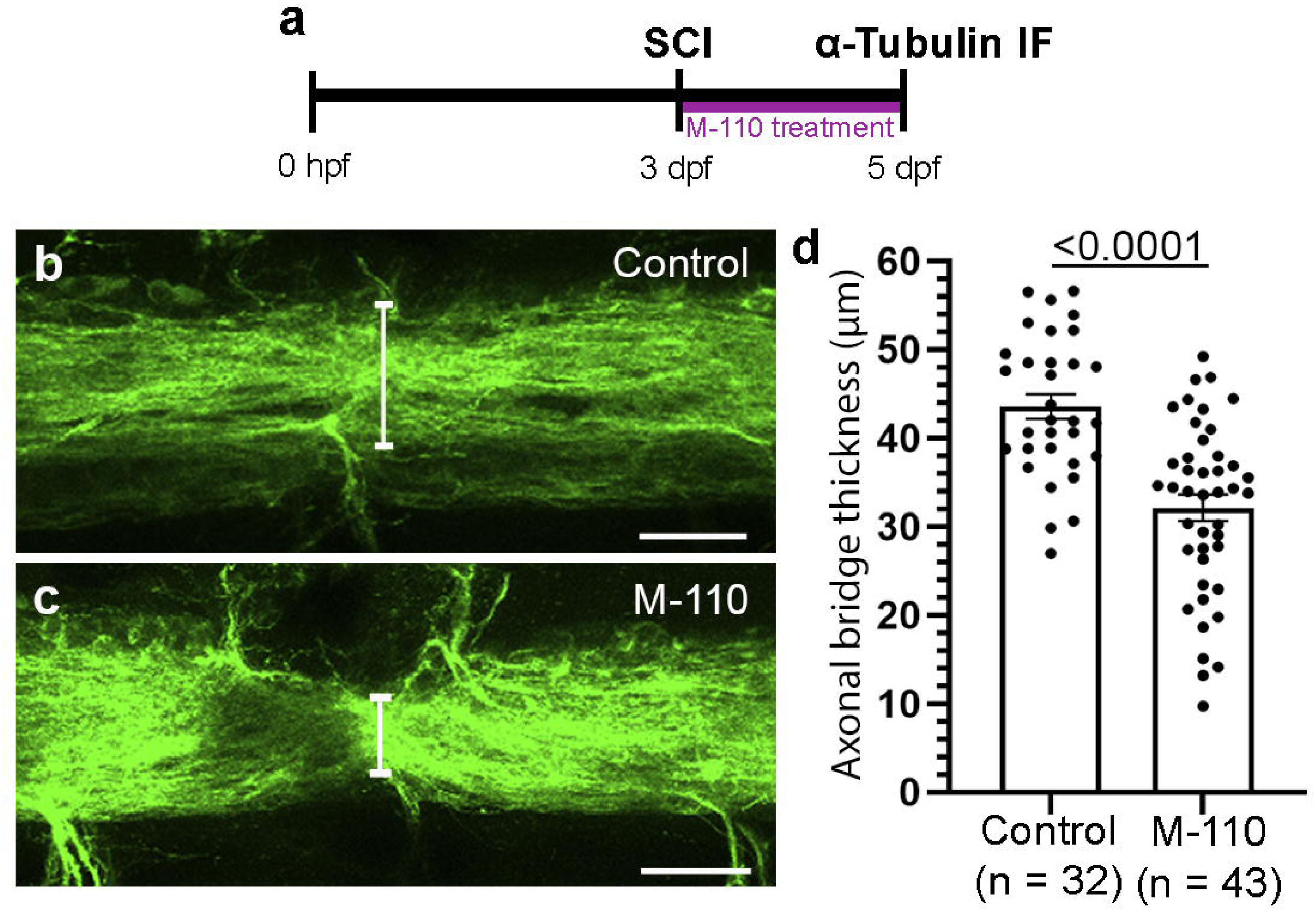
Pharmacological inhibition of Pim3 reduces axonal regeneration after SCI in larval zebrafish. (a) Schematic representation of the experimental design. Larval zebrafish underwent a complete SCI at 3 dpf and were treated with the selective Pim3 inhibitor M-110 (10 µM) or vehicle (DMSO) for 2 days. At 5 dpf (2 dpl), larvae were processed for whole-mount anti-acetylated α-tubulin immunofluorescence to assess axonal regeneration. (b, c) Representative confocal photomicrographs showing acetylated α-tubulin immunofluorescence (green) at the SCI site in control (b) and M-110-treated (c) larvae at 2 days post-lesion. White vertical lines indicate the dorsoventral thickness of the regenerated axonal bridge at its narrowest point. (d) Quantification of axonal bridge thickness in control (n = 32; 43.58 ± 1.42 µm) and M-110-treated (n = 43; 32.11 ± 1.49 µm) larvae. M-110 treatment significantly reduced axonal bridge thickness compared with controls (Unpaired t test). Data are presented as mean ± SEM, with each dot representing one animal. The exact p-value is indicated in the graph (p < 0.0001). Scale bars: b, c: 50 µm.

### 3.5. Efficient CRISPR/Cas9-mediated mosaic editing of the pim3 locus revealed by Sanger sequencing and TIDE deconvolution

We then sought to corroborate the pharmacological findings by generating *pim3* zebrafish crispants (F0 somatic mutants). Sanger chromatograms from F0 crispants showed the expected mosaic sequence pattern at the three targeted *pim3* cut sites, with progressive peak superposition downstream of the predicted cleavage positions in both exon 1 and exon 2, consistent with heterogeneous indel formation in injected embryos (Fig. 4a). TIDE deconvolution of QC-passing amplicons confirmed efficient editing across both targeted exons. Notably, all embryos included in the final TIDE dataset showed evidence of editing in at least one targeted exon, indicating detectable editing in 100% of successfully quantified embryos. After quality control, exon 2 frameshift estimates were obtained for 8 embryos and exon 1 estimates for 7 embryos; accordingly, the global KO proxy could be calculated only for the 7 embryos with valid measurements for both exons. Using the conservative embryo-level summary, median frameshift disruption was 39.5% (interquartile range [IQR] 27.1-43.7) for exon 1 and 41.7% (34.7-71.1) for exon 2, and the combined global KO proxy reached 63.2% (55.3-74.4) (Fig. 4b). Guide-resolved analysis showed broadly concordant editing across the locus, with both exon 2 guide-specific readouts supporting substantial frameshift generation across all embryos and the exon 1 guide yielding measurable editing in 7 embryos (Fig. 4c).

**Figure 4.**
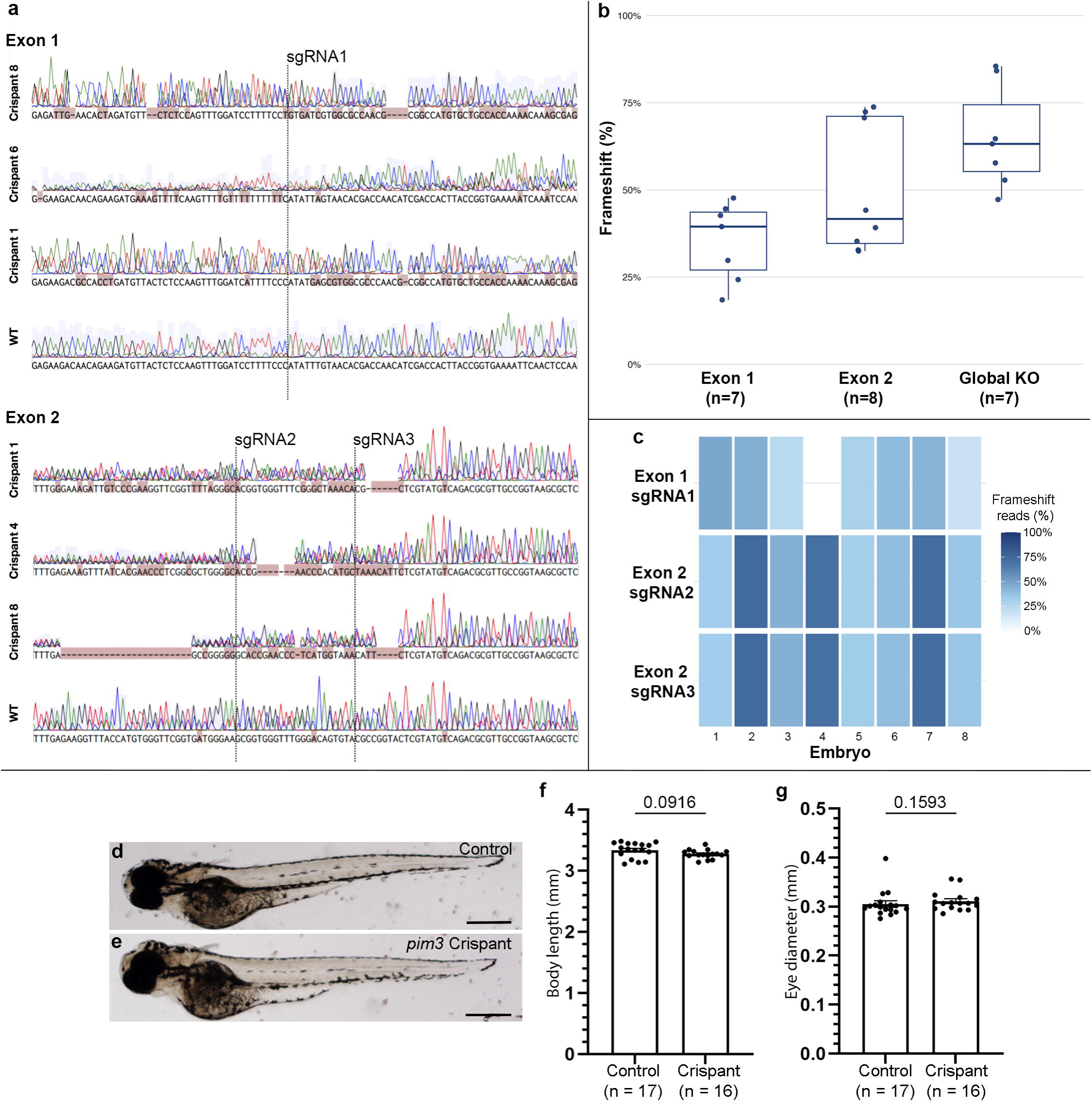
Sanger- and TIDE-based assessment of CRISPR/Cas9 editing at the *pim3* locus in F0 crispants. (a) Representative Sanger chromatograms showing mosaic editing patterns at the three targeted *pim3* cut sites. The upper panel corresponds to exon 1 and the lower panel to exon 2. Vertical dashed lines indicate the predicted Cas9 cleavage positions. Peak superposition downstream of the cut sites is consistent with heterogeneous indel formation in injected embryos. (b) Embryo-level conservative frameshift estimates for exon 1 (n = 7), exon 2 (n = 8) and the derived global KO proxy (n = 7). The global KO proxy was calculated only for embryos with QC-passing measurements for both exons. Each point represents one embryo; boxplots show the median and interquartile range. (c) Heatmap of conservative guide-level frameshift estimates across embryos. Rows correspond to the exon 1 guide and the two exon 2 guides, and columns correspond to individual embryos. Fill intensity indicates the percentage of frameshift alleles inferred by TIDE. Missing values indicate embryos for which a given guide-specific readout did not pass quality control. (d, e) Representative photomicrographs showing the gross morphology of control (d) and *pim3* crispant (e) zebrafish larvae at 4 dpf. Control larvae were injected with Cas9 and a non-targeting GFP sgRNA, whereas *pim3* crispants were injected with Cas9 and three sgRNAs targeting *pim3*. (f, g) Quantification of body length (f) and eye diameter (g) in control (n = 17; body: 3.33 ± 0.03 mm; eye: 0.31 ± 0.007 mm) and *pim3* crispant (n = 16; body: 3.27 ± 0.018 mm; eye: 0.31 ± 0.005 mm) larvae at 4 dpf. No statistically significant differences were observed between groups in either body length or eye diameter, indicating that somatic disruption of *pim3* does not cause overt morphological abnormalities at this developmental stage (body: Unpaired t test; eye: Mann-Whitney test). Data are presented as mean ± SEM, with each dot representing one animal. Exact p-values are indicated in the graphs. Scale bars: d,e: 1 mm.

Because the union summary integrates repeated molecular readouts from the same embryo, it yielded systematically higher descriptive estimates than the conservative summary, increasing median frameshift values to 44.6% (35.8-56.8) for exon 1 and 85.5% (80.4-95.6) for exon 2, while raising the median global KO proxy to 92.5% (85.5-97.0) (Suppl. Fig. 1a,b). As expected, total indel burdens were higher than frameshift-only estimates, with conservative median total indel values of 52.8% for exon 1 and 81.5% for exon 2 (Suppl. Fig. 1c), and guide-level indel profiles were consistent with the same overall pattern across embryos (Suppl. Fig. 1d). Likewise, guide-level frameshift distributions supported substantial editing at all three target sites, with the two exon 2 guides showing broadly similar performance across the analysed embryos (Suppl. Fig. 1e). These amplicon-based TIDE measurements quantify local indel spectra around the sequenced cut sites and therefore are unlikely to fully capture large deletions spanning the interval between exon 1 and exon 2; such alleles may be underrepresented, particularly if they remove one of the exon-specific primer binding sites and fail to amplify.

### 3.6. Pim3 crispants also exhibit axon regeneration and locomotor deficits after SCI

At 4 dpf, *pim3* crispants showed no differences in body length or eye diameter compared with GFP sgRNA/Cas9-injected control larvae (Fig. 4d-g). No oedema or depigmentation was observed in *pim3* crispants. Together, these findings indicate that somatic disruption of *pim3* was not associated with overt developmental and morphological abnormalities at this stage, supporting the use of this model to investigate the role of *pim3* in axonal regeneration following SCI performed at 3 dpf.

At 2 dpl, *pim3* crispants showed a significant reduction in spontaneous axonal bridge regeneration as compared with GFP sgRNA/Cas9-injected control larvae (Fig. 5a-d). This reduction in axonal regeneration was accompanied by impaired swimming performance, as *pim3* crispants displayed a significantly shorter swimming distance than GFP sgRNA/Cas9-injected controls (Fig. 5e-g).

**Figure 5.**
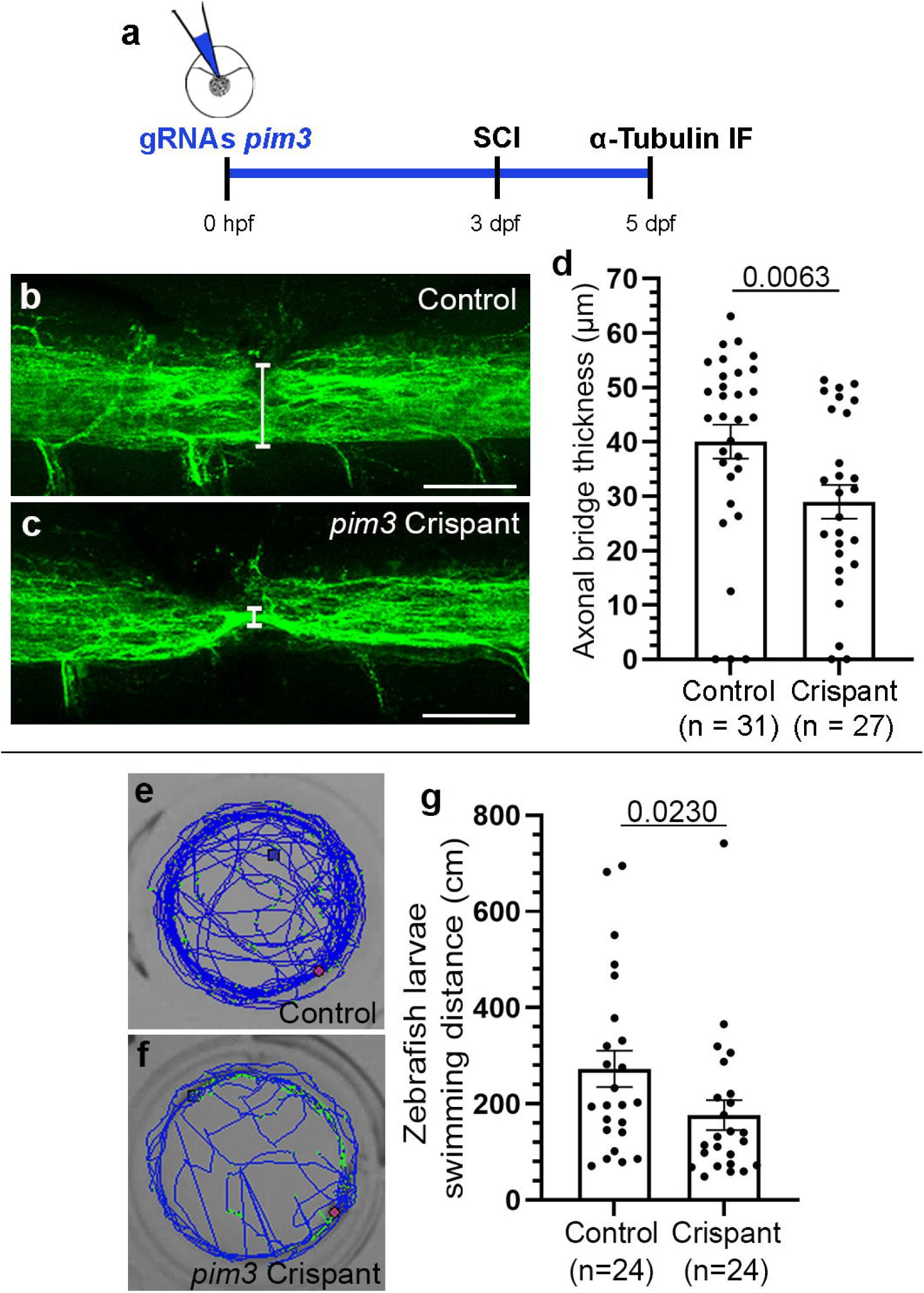
CRISPR/Cas9-mediated somatic disruption of *pim3* impairs axonal regeneration and swimming performance after SCI in larval zebrafish. (a) Schematic representation of the experimental design. Zebrafish embryos were injected at the one-cell stage with Cas9 and three sgRNAs targeting *pim3* or a non-targeting GFP sgRNA (control). Larvae underwent a complete SCI at 3 dpf, and axonal regeneration was assessed at 5 dpf (2 dpl) by whole-mount anti-acetylated α-tubulin immunofluorescence. (b, c) Representative confocal photomicrographs showing acetylated α-tubulin immunofluorescence (green) at the SCI site in control (b) and *pim3* crispant (c) larvae at 2 dpl. White vertical lines indicate the dorsoventral thickness of the regenerated axonal bridge at its narrowest point. (d) Quantification of axonal bridge thickness in control (n = 31; 39.99 ± 3.12 µm) and *pim3* crispant (n = 27; 28.98 ± 3.09 µm) larvae. Somatic disruption of *pim3* significantly reduced axonal bridge thickness compared with controls (Mann-Whitney test). (e, f) Representative swimming trajectories of control (e) and *pim3* crispant (f) larvae recorded during the locomotor assay at 5 dpf (2 dpl). (g) Quantification of total swimming distance in control (n = 24; 272.4 ± 37.67 cm) and *pim3* crispant (n = 24; 176.8 ± 30.84 cm) larvae. *pim3* crispants exhibited a significant reduction in swimming distance compared with controls (Mann-Whitney test). Data are presented as mean ± SEM, with each dot representing one animal. Exact p-values are indicated in the graphs (d, p = 0.0063; g, p = 0.0230). Scale bars: b,c: 50 µm.

Together with the pharmacological data obtained in lampreys and zebrafish, these findings support an evolutionarily conserved role for Pim3 in promoting axonal regeneration after SCI in regeneration-competent vertebrates, as both pharmacological inhibition and somatic genetic disruption of *pim3* impaired axonal regeneration.

### 3.7. Pim3 inhibition does not alter caspase activation in descending neurons of lampreys after SCI

To investigate whether the pro-regenerative role of Pim3 is related to the inhibition of apoptotic signalling, we assessed caspase activation in individually identifiable descending neurons of larval sea lampreys following complete SCI. Animals were treated with M-110 during the first 2 weeks after SCI, and caspase activation was evaluated at 2 wpl using FLICA labelling. Quantification of mean FLICA fluorescence intensity revealed no significant differences between M-110-treated animals and DMSO-treated controls (Fig. 6a-c). Thus, the reduction in axonal regeneration following Pim3 inhibition was not accompanied by a significant change in caspase activation at 2 wpl. These findings suggest that impaired regeneration after Pim3 inhibition cannot be readily attributed to increased early caspase activity and, more importantly, that the pro-regenerative role of Pim3 may be independent of the suppression of caspase-dependent apoptotic signalling.

**Figure 6.**
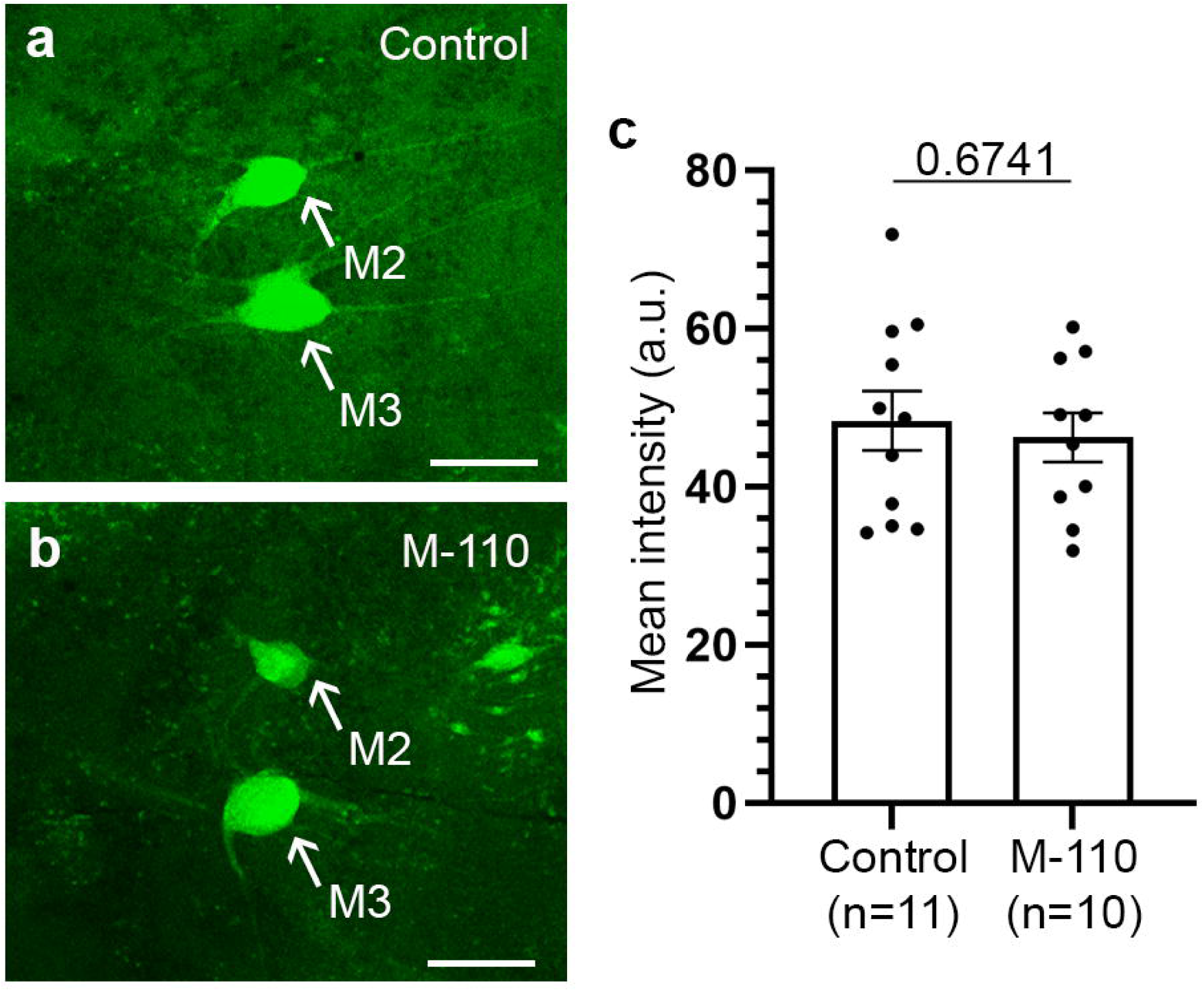
Pim3 inhibition does not alter caspase activation in descending neurons after SCI in lampreys. (a, b) Representative confocal photomicrographs of whole-mounted brains showing FLICA-labelled descending neurons in control (a) and M-110-treated (b) animals. Arrows indicate the position of the identifiable M2 and M3 neurons. (c) Quantification of mean FLICA fluorescence intensity (a.u.) per animal in control (n = 11, 48.32 ± 3.79 a.u.) and M-110-treated (n = 10, 46.21 ± 3.10 a.u.) groups. M-110 treatment did not alter caspase activation compared with controls (Unpaired t-test; p = 0.6741). Data are presented as mean ± SEM, with each dot representing one animal. Scale bars: a,b: 100 µm.

## 4. Discussion

Our findings support an evolutionarily conserved role for Pim3 in spontaneous axonal regeneration after SCI in regeneration-competent vertebrates. The concordant effects of pharmacological inhibition in lampreys and zebrafish, together with somatic disruption of *pim3* in zebrafish, provide complementary evidence for its contribution to regeneration. Neuronal expression in both species and the rapid increase in *pim3* expression after SCI in zebrafish further support its involvement in the endogenous injury response. Whether increasing Pim3 activity is sufficient to enhance axonal regeneration after SCI remains to be determined.

Our previous work showed that activation of GABAB receptors promotes neuronal survival and axonal regeneration in identifiable descending neurons of lampreys (Romaus-Sanjurjo et al., 2018), and transcriptomic analyses of baclofen-treated brainstems provided a basis for identifying *pim3* as a candidate kinase promoting regeneration after SCI (Sobrido-Cameán et al., 2020; see above). Our functional analyses now demonstrate that disrupting Pim3 activity impairs spontaneous axonal regeneration. This is important because the role of Pim3 in axon regeneration and in neurons more generally has remained largely unexplored.

PIM kinases can suppress apoptotic signalling through phosphorylation of the pro-apoptotic protein BCL2-associated agonist of cell death (BAD) (Macdonald et al., 2006). In our lamprey experiments, however, impaired regeneration following Pim3 inhibition was not accompanied by a significant change in polycaspase activation at 2 wpl. This finding suggests that its pro-regenerative function may involve mechanisms, such as directly promoting axonal regrowth, beyond the suppression of early apoptotic signalling. Nevertheless, neuronal death after SCI in lampreys develops over several weeks, so the absence of a difference at this early time point does not exclude later effects on neuronal survival (Shifman et al., 2008).

The effects on axonal regeneration were accompanied by alterations in locomotor behaviour, although their expression differed between models. Zebrafish crispants exhibited reduced swimming distance, whereas M-110-treated lampreys showed reduced tail-beat frequency despite preserved swimming velocity. Previous work in injured lampreys already showed that the relationship between frequency and amplitude is altered to reach similar swimming velocities as compared to uninjured animals (Fies et al., 2021; González-Llera et al., 2024b). These observations highlight the value of assessing swimming kinematics alongside overall locomotor output. The non-significant increase in movement amplitude in lampreys raises the possibility of compensation, although this interpretation requires further testing.

Our work also provides a genetic tool for future investigation of Pim3 in zebrafish through the development of efficient sgRNAs against *pim3*. It should be considered that genetic characterisation of *pim3* crispants relied on TIDE deconvolution of exon-specific Sanger amplicons, which primarily characterises local indels around the sequenced cut sites (Brinkman et al., 2014). Large deletions spanning exons 1 and 2 may therefore be underrepresented, particularly when they remove primer-binding sites and prevent amplification. Although the amplicon-based design limits our ability to detect and quantify these larger deletions, such mutations are plausible outcomes of the multi-guide strategy and could contribute to functional Pim3 loss. The reported TIDE-based estimates may therefore underestimate the extent of editing and functional Pim3 loss.

### 4.1. Open questions and limitations of the present study

Our expression data revealed that *pim3* is expressed in CNS neurons in both species, including individually identifiable descending neurons in lampreys. However, both pharmacological treatment and somatic mutagenesis were broadly applied rather than restricted to descending neurons. We therefore cannot distinguish a neuron-intrinsic requirement for Pim3 from indirect effects mediated by other cell types expressing Pim3. This distinction is relevant because non-neuronal cells regulate the extracellular matrix that supports axonal regeneration in zebrafish (Wehner et al., 2017; Kolb et al., 2023) and immune cells also regulate axon regeneration (Tsarouchas et al., 2018; John et al., 2025; Tian et al., 2026). Cell-type-specific inhibition and rescue experiments will be needed to establish the cellular site of action. Furthermore, M-110 preferentially inhibits Pim3 but also targets other PIM family members (Chang et al., 2010), reinforcing the importance of the complementary genetic evidence generated in our study.

Finally, an important next step will be to identify the substrates phosphorylated by Pim3 to promote axonal regeneration. STAT3 signalling is a plausible downstream pathway: PIM3 inhibition or knockdown reduces STAT3 Tyr705 phosphorylation in cancer cells (Chang et al., 2010), while STAT3 promotes the initiation of axonal regeneration in sensory neurons (Bareyre et al., 2011). More specifically, phosphorylation of STAT3 at Tyr705 and Ser727 is required for maximal sympathetic axon regrowth in vitro (Pellegrino and Habecker, 2013). These findings support investigating STAT3 signalling in our models. In pilot experiments, we tested two antibodies raised against phosphorylated mammalian STAT3, but neither provided reliable results in zebrafish under our experimental conditions (data not shown). In the future, phosphoproteomic profiling, biochemical kinase assays, generation of antibodies validated for lamprey or zebrafish phospho-STAT3 and pathway-specific rescue experiments could identify the relevant substrates and determine whether STAT3 signalling contributes to the pro-regenerative effects of Pim3.

### 4.2. Concluding remarks

Together, our findings identify Pim3 as a positive regulator of spontaneous axonal regeneration in lampreys and zebrafish. Convergent pharmacological and genetic evidence supports a conserved regenerative function that may extend beyond the suppression of apoptosis by inhibition of caspase activation. Confirming neuronal-intrinsic requirement and identifying downstream phosphorylation targets will be essential to understand this effect. The central question is now whether enhancing Pim3 activity can improve axonal regeneration in mammalian models where spontaneous CNS repair remains limited.

## Supplementary figure legend

**Supplementary Figure 1.** Supplementary TIDE-based analyses of editing at the *pim3* locus. (a) Embryo-level frameshift estimates for exon 1, exon 2 and the global KO proxy under the conservative and union summaries. The conservative summary corresponds to the maximum value across repeated readouts, whereas the union summary represents a descriptive composite integration of repeated molecular readouts from the same embryo. (b) Paired comparison of conservative and union global KO estimates in embryos with valid measurements for both exons. Each line connects the two summaries for the same embryo. (c) Embryo-level total indel estimates for exon 1 and exon 2 under the conservative and union summaries. (d) Guide-level total indel estimates across embryos, shown separately for the exon 1 guide and the two exon 2 guides under both conservative and union summaries. (e) Guide-level frameshift distributions across embryos under conservative and union summaries. Each point represents one embryo, and boxplots indicate the median and interquartile range. Together, these supplementary analyses show that union-based summaries systematically yield higher descriptive estimates than conservative summaries, while preserving the overall pattern of editing across exons and guides.

## Author contributions

Ana Salgueiro-Lago: investigation, formal analysis, writing - review and editing; Laura González-Llera: investigation, formal analysis, writing - review and editing; Gabriel N. Santos-Durán: investigation, formal analysis; Álvaro J. Arana: investigation, formal analysis, writing - original draft; Cecilia Jiménez-López: investigation, formal analysis; Juan Pérez-Fernández: formal analysis, resources, writing - original draft; Laura Sánchez: resources, funding acquisition, writing - review and editing; Antón Barreiro-Iglesias: conceptualization, resources, funding acquisition, formal analysis, supervision, writing - original draft.

