## Supplementary figures and images for "The Pim3 kinase is required for spontaneous axon regeneration after spinal cord injury in lampreys and zebrafish"

### Supplementary Figure 1

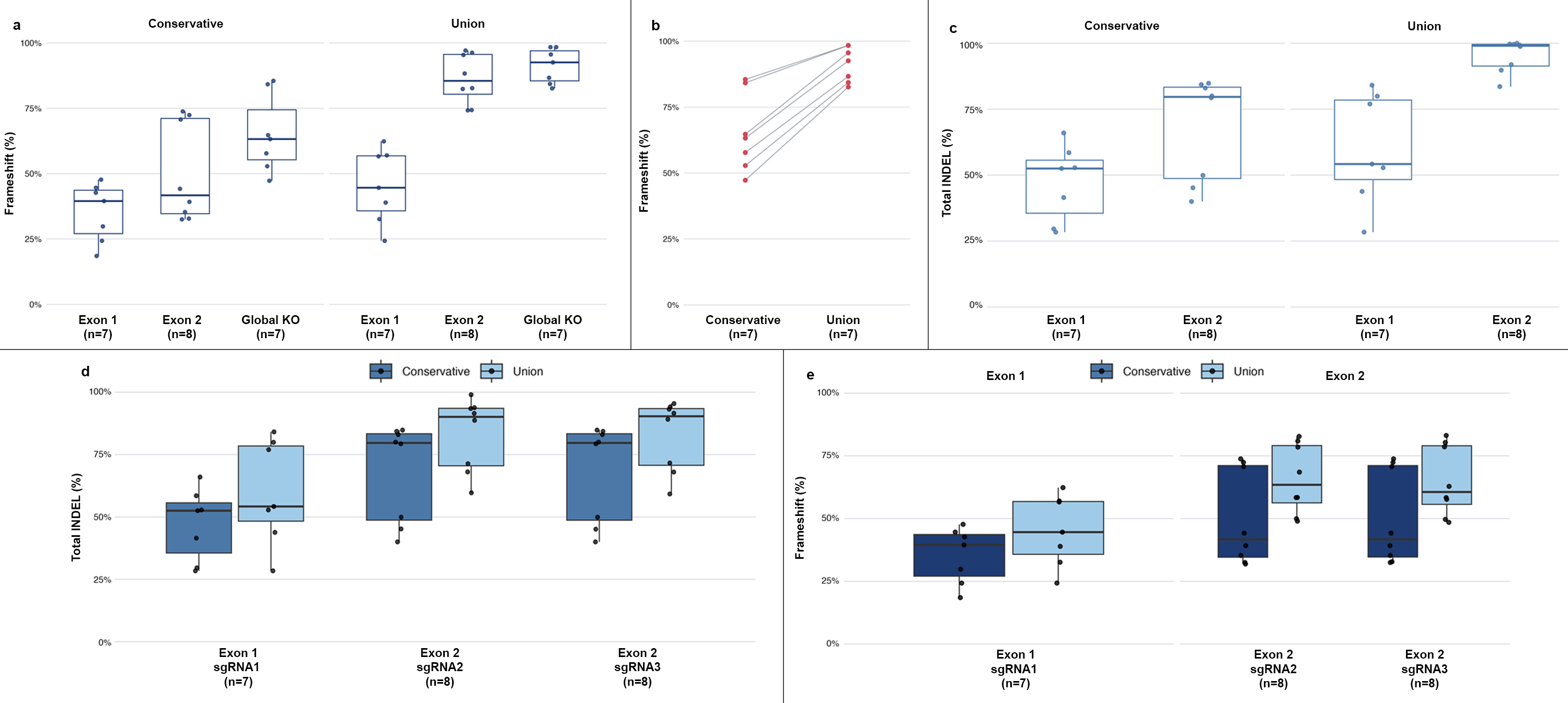
